# Mechanistic Modeling of KCa Channel–Driven Pacemaker-like Ca²⁺ Oscillations in Glioblastoma Cells

**DOI:** 10.64898/2026.12.18.775184

**Authors:** Mehrosh Ahmed, Jan Rombouts, Melina Mueller, Dirk C. Hoffmann, David Hausmann, Sophie Heuer, Frank Winkler, Geneviève Dupont

**Affiliations:** Unit of Theoretical Chronobiology, Université Libre de Bruxelles (ULB), Faculté des Sciences, Boulevard du Triomphe, Brussels, Belgium; Neurology Clinic, University Hospital Heidelberg, INF 400, 69120 Heidelberg, Germany; Clinical Cooperation Unit Neurooncology, German Cancer Consortium (DKTK), German Cancer Research Center (DKFZ), 69120 Heidelberg, Germany

**Keywords:** calcium signaling, store-operated Ca^2+^ entry (SOCE), inositol 1,4,5-trisphosphate (IP_3_), calcium-activated potassium channels, computational model, tumor, glioma

## Abstract

Glioblastoma is an incurable brain tumor characterized by its notorious resistance against all established therapies. Driving tumor progression, a small fraction of glioblastoma cells displays slow spontaneous Ca²⁺ oscillations that constantly activate the tumor cell network via intercellular tumor microtubes, thereby promoting tumor growth and progression. The spontaneous activity of these pacemaker-like glioblastoma cells has been linked to their specific, atypical expression of Ca²⁺-activated K⁺ (KCa) channels, suggesting a potential therapeutic vulnerability.

In this study, we investigate the mechanism of Ca²⁺ oscillations in glioblastoma pacemaker cells using computational modeling closely based on experimental observations. The model incorporates Ca²⁺ exchange between the cytosol and endoplasmic reticulum, membrane voltage dynamics, and KCa channel activity. Simulations reproduce the experimentally observed requirement for KCa channels in generating spontaneous Ca²⁺ oscillations. They show that oscillatory activity depends on the inositol-1,4,5-trisphosphate (IP_3_)-sensitive periodic Ca²⁺ cycling between the endoplasmic reticulum and cytosol, as in other cell types, but that this mechanism is licensed by KCa channel function. At low expression levels, KCa channels hyperpolarize the plasma membrane and thereby reduce the influx through Ca^2+^ voltage-gated channels, an influx that suppresses oscillations by masking the Ca²⁺-dependent regulation of IP₃ receptors. At higher expression levels, KCa channels enhance cellular Ca²⁺ refilling by increasing the driving force for store-operated Ca²⁺ entry. The model further predicts that both KCa3.1 and KCa2.3 channels can support Ca²⁺ oscillations, although KCa2.3 is less effective—an outcome confirmed experimentally.

In summary, here we provide the first mathematical modeling of a crucial pathobiological mechanism in aggressive brain tumors, providing a conceptual framework for further mechanistic understanding and therapeutic intervention.

**Author summary:** In this study, we set out to understand why a small group of glioblastoma cells behaves like “pacemakers” that drive tumor activity. These cells show slow, spontaneous calcium fluctuations that activate neighboring tumor cells through thin, elongated cellular connections. Because this signaling helps the tumor grow and resist treatment, understanding how it works could reveal new therapeutic opportunities.

To do this, we created a detailed computer model that re-creates the calcium dynamics measured in experiments. Our model brings together the main cellular processes that shape calcium signaling: exchange between internal stores and the cytosol, plasma membrane voltage changes, and the activity of calcium-dependent potassium channels. Through simulations, we were able to pinpoint how these channels enable oscillations by modifying membrane voltage and calcium influx. We also explored how different potassium channel subtypes vary in their effectiveness.

This work provides a theoretical foundation for targeting these channels to disrupt tumor-wide signaling in glioblastoma.

## Introduction

Changes in intracellular Ca^2+^ concentrations ([Ca^2+^]_i_] have been identified in many cell types. They are known to regulate a variety of intracellular processes and physiological responses (Berridge et al., 2003). These variations most often take the form of periodic spikes or oscillations, with shapes, amplitudes and frequencies that much depend on the cell type and, if there is one, the nature of the stimulus. Additionally, these oscillations may selectively activate frequency decoding programs (Smedler and Uhlén, 2014 ; Wacquier et al., 2019), including NF-κB, MAPK and CaMK4-signaling that promote tumor progression in glioblastoma (Hausmann et al., 2023; Wang et al., 2026).

While Ca^2+^ oscillations have mostly been identified in healthy cells, Ca^2+^-mediated signaling has also been shown to be used by cancer cells and to play a critical role in disease development (Marchi et al., 2020). In particular, glioblastoma cells display robust Ca^2+^ activity that correlates with tumor growth (Hausmann et al., 2023). Glioblastoma is the most common and deadliest form of primary brain tumor in adults. It is still incurable because of its invasive growth and high resistance against therapies (Weller et al., 2015). Of particular interest is the observation of the establishment of a network of glioblastoma cells connected by tumor microtubes (TMs) which convey intercellular Ca^2+^ waves during cancer progression. This network involves a small population of glioblastoma cells. Residing in the hubs of the scale-free small-world communicating tumor cell networks, pacemaker cells are the most highly connected ones and drive the oscillatory Ca^2+^ signals in the network. Targeted inhibition of pacemaker cells by physical ablation reduces the Ca^2+^ activity in the network and tumor cell viability, thereby uncovering the crucial role played by these cells in the development of the disease. To uncover the mechanism driving this spontaneous Ca^2+^ activity, pacemaker cells were characterized by pharmacological screening (Hausmann et al., 2023) and transcriptomic profiling (Hoffmann et al., in press). These studies revealed that Ca^2+^-sensitive potassium channels (KCa) are essential for the Ca^2+^ oscillations and associated proliferation. Because genetic or pharmacological interference with these channels reduced global Ca^2+^ activity in the population and tumor viability, KCa channels represent a cancer cell vulnerability that could be exploited to develop new therapeutic strategies (Deneen, 2023; Hausmann et al., 2023; Beichert et al., 2025; Zhang et al., 2025).

In most cell types, Ca^2+^ oscillations rely on a cyclical exchange of Ca^2+^ between the cytoplasm and the endoplasmic reticulum (ER) mediated mostly by the SERCA pumps and the inositol 1,4,5-trisphosphate receptor (IP_3_R) that transport Ca^2+^ in and out the ER, respectively. IP_3_, which opens the IP_3_R, is synthesized by phospholipase C (PLC). In glioblastoma cells, knocking down the type 2 IP_3_R significantly attenuates Ca^2+^ transients, while liberation of caged IP_3_ promotes Ca^2+^ activity (Wang et al., 2026). The Ca^2+^-releasing activity of the IP_3_R is regulated by cytosolic Ca^2+^: low concentrations activate release while high concentrations slowly close the channels. This biphasic regulation of the IP_3_R by Ca^2+^ is the core of the oscillatory mechanism (Dupont et al., 2016). Ca^2+^ is actively removed from the cytoplasm to the extracellular space by PMCA’s and by the Na^+^/Ca^2+^ exchanger NCX. An additional mechanism, known as store-operated Ca^2+^ entry (SOCE), is thus necessary to sustain the oscillations by replenishment of intracellular Ca^2+^ (Sneyd et al., 2004). This mechanism, which relies on the STIM/ORAI machinery (Putney, 2018), allows the entry of Ca^2+^ from the extracellular medium into the cytosol when the ER becomes depleted of Ca^2+^. In some cell types, Ca^2+^ also enters the cell through voltage-gated Ca^2+^ channels (VGCC). Targeting these processes with appropriate inhibitors suggest that the classical core oscillatory mechanism identified in most cell types is also active in glioblastoma cells (Hausmann et al., 2023). As mentioned, oscillations in glioblastoma cells are also dependent on the expression of Ca^2+^-sensitive K^+^ (KCa) channels in the plasma membrane (Fioretti et al., 2009; Hausmann et al., 2023). It was proposed that these channels participate in the oscillatory mechanism by hyperpolarizing the plasma membrane (PM) and thereby increasing the driving force for Ca^2+^ entry. However, a detailed mechanistic understanding of the involvement of KCa channels in the Ca^2+^ oscillatory mechanism of glioblastoma cells is still lacking.

To computationally investigate the impact of KCa channels on the Ca^2+^ oscillatory activity, it is necessary to consider the dynamics of membrane voltage in the model. Catacuzzeno et al. (2012) indeed proposed a model for Ca^2+^ oscillations and their synchronization among connected glioblastoma cells taking membrane voltage into account. For simplicity, the electrical state of the PM was determined by a limited number of arbitrary currents and SOCE was not included. The model predicted that an increase in the cell KCa conductance results in larger and higher amplitude Ca^2+^ oscillations. This model was later extended to analyze the propagation of the Ca^2+^ activity in networks of glioblastoma cells characterized by different architectures (Shyntar and Hillen, 2026). However, these models did not predict that oscillations could not arise when this conductance was set to small or nil values.

In this study, we propose a model that describes the dynamics of Ca^2+^ and of membrane voltage in glioblastoma cells, with the two variables being coupled via the KCa channels and the VGCC. Following observations in glioblastoma cells, we first consider KCa3.1 channels that have high Ca^2+^ sensitivity and intermediate conductance. After presenting the main features of the model, we perform an *in silico* pharmacological screening to compare the simulation results with the experimental observations obtained when treating the cells with specific inhibitors. The model predicts that KCa channels on the one hand decrease Ca^2+^ entry via voltage-gated Ca^2+^ channels at low expression levels, and on the other hand promote refilling of cell Ca^2+^ by increasing the driving force for Ca^2+^ entry via SOCE at higher expression levels, which could be validated experimentally. Finally, the model is used to predict if, and in which conditions, KCa2.3 and BK channels, which differ by their Ca^2+^ and/or voltage regulation and by their conductance, would be able to induce Ca^2+^ oscillations, supporting the development of novel therapies targeting pacemaker-like glioblastoma cells by KCa2.3 channel inhibition (Hoffmann et al., in press).

## Results

### Short description of the model

Ca²⁺ oscillations in glioblastoma cells typically display a period of 60–120 s and a relatively small amplitude (Hausmann et al., 2023), as illustrated by the representative traces from *in vitro* glioblastoma cells shown in Fig. 1A. The Ca²⁺ fluxes underlying these oscillations are summarized in Fig. 1B, together with the main ionic transport mechanisms that regulate membrane voltage. Cytosolic Ca²⁺ is exchanged with ER stores through the Ca²⁺-sensitive IP₃ receptor (IP₃R) and the SERCA pump. Ca²⁺ can also exit the cell via the plasma-membrane Ca²⁺-ATPase (PMCA) or the Na⁺/Ca²⁺ exchanger (NCX). Ca²⁺ entry occurs through the ORAI/STIM complex, which mediates store-operated Ca²⁺ entry (SOCE), and through voltage-gated Ca²⁺ channels (VGCCs). For simplicity, the model incorporates a single representative VGCC type, encompassing T-type channels and potentially others such as L-type, N-type or P/Q-type. Both NCX and VGCCs influence the plasma-membrane voltage, which is however primarily determined by voltage-dependent Na⁺ and K⁺ currents. Importantly, glioblastoma cells that exhibit spontaneous Ca²⁺ oscillations also express Ca²⁺-activated K⁺ (KCa) channels, which promote K⁺ efflux and membrane hyperpolarization when activated (Hausmann et al., 2023).

**Figure 1.**
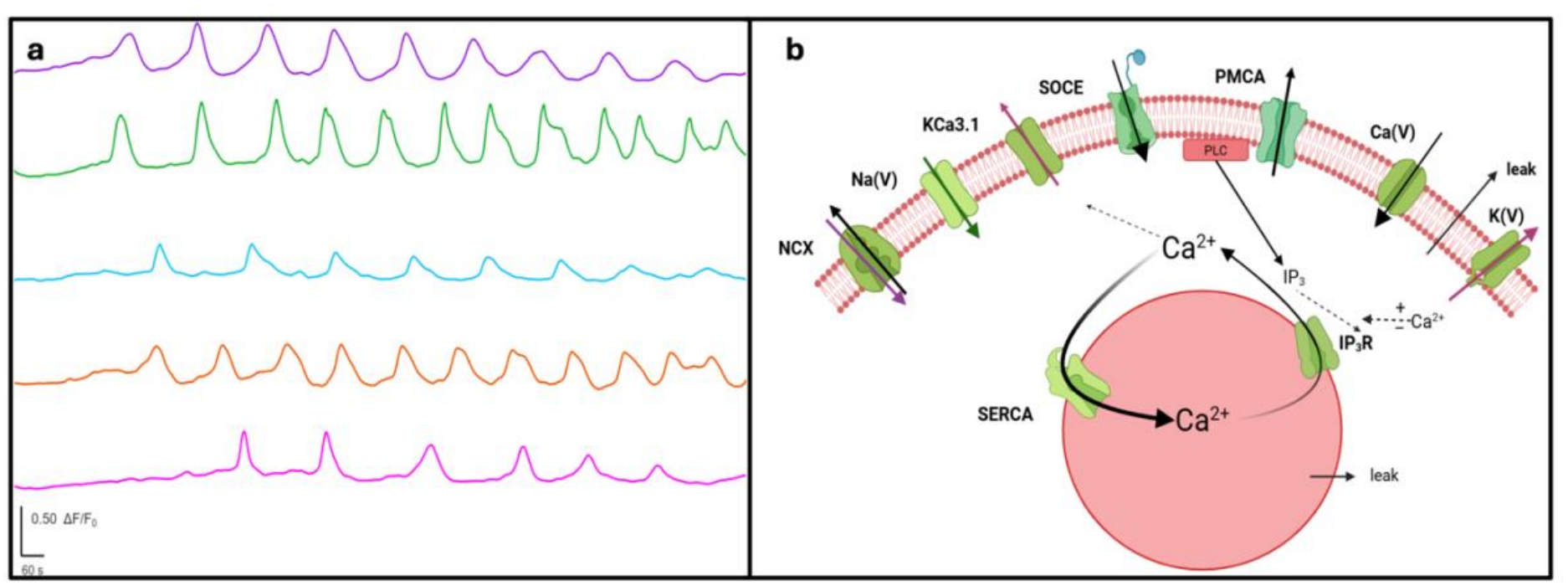
**A.** Representative traces of spontaneous Ca^2+^ fluorescence in S24 glioblastoma cells *in vitro*. For details about the experimental methods, see Hausmann et al. (2023). **B.** Schematic representation of the main processes involved in Ca^2+^ dynamics and membrane voltage regulation in glioblastoma cells. Their dynamic evolutions and regulations are described mathematically by the equations provided in the Methods section. NCX: Na^+^/Ca^2+^ exchanger, Na(V): voltage gated Na^+^ channels, KCa3.1: Ca^2+^ sensitive K^+^ channels 3.1, SOCE: store-operated Ca^2+^ entry, PMCA: plasma-membrane Ca^2+^ ATPase, Ca(V): voltage gated Ca^2+^ channels, leak: leak current, K(V): voltage-sensitive K^+^ channels, IP_3_: inositol 1,4,5-trisphosphate, IP_3_R: IP_3_ receptor, SERCA: sarco- or endoplasmic reticulum Ca^2+^ ATPase, leak: Ca^2+^ leak.

The model provides a mathematical description of these processes, combining classical expressions in enzymatic kinetics with the Hodgkin–Huxley formalism. Equations and parameter values are presented in the Methods section.

### Oscillatory behavior

Using the equations defined in the Methods section and the parameter set from Table 2, we simulated Ca^2+^ dynamics in glioblastoma cells. For the default parameter values and at a low IP₃ concentration ([IP₃] = 0.1 μM), cytosolic and ER Ca²⁺ concentrations stabilize at 0.14 μM and 810 μM, respectively. The membrane voltage is −83.8 mV, consistent with the low resting potential reported for astrocytes (Deemyad et al., 2018). Increasing [IP₃] induces low-amplitude Ca²⁺ oscillations, as shown in Fig. 2A. The requirement for IP₃ production to trigger oscillations is consistent with the absence of Ca²⁺ oscillations in glioblastoma cells treated with the PLC inhibitor U73122 (Table 1).

**Figure 2.**
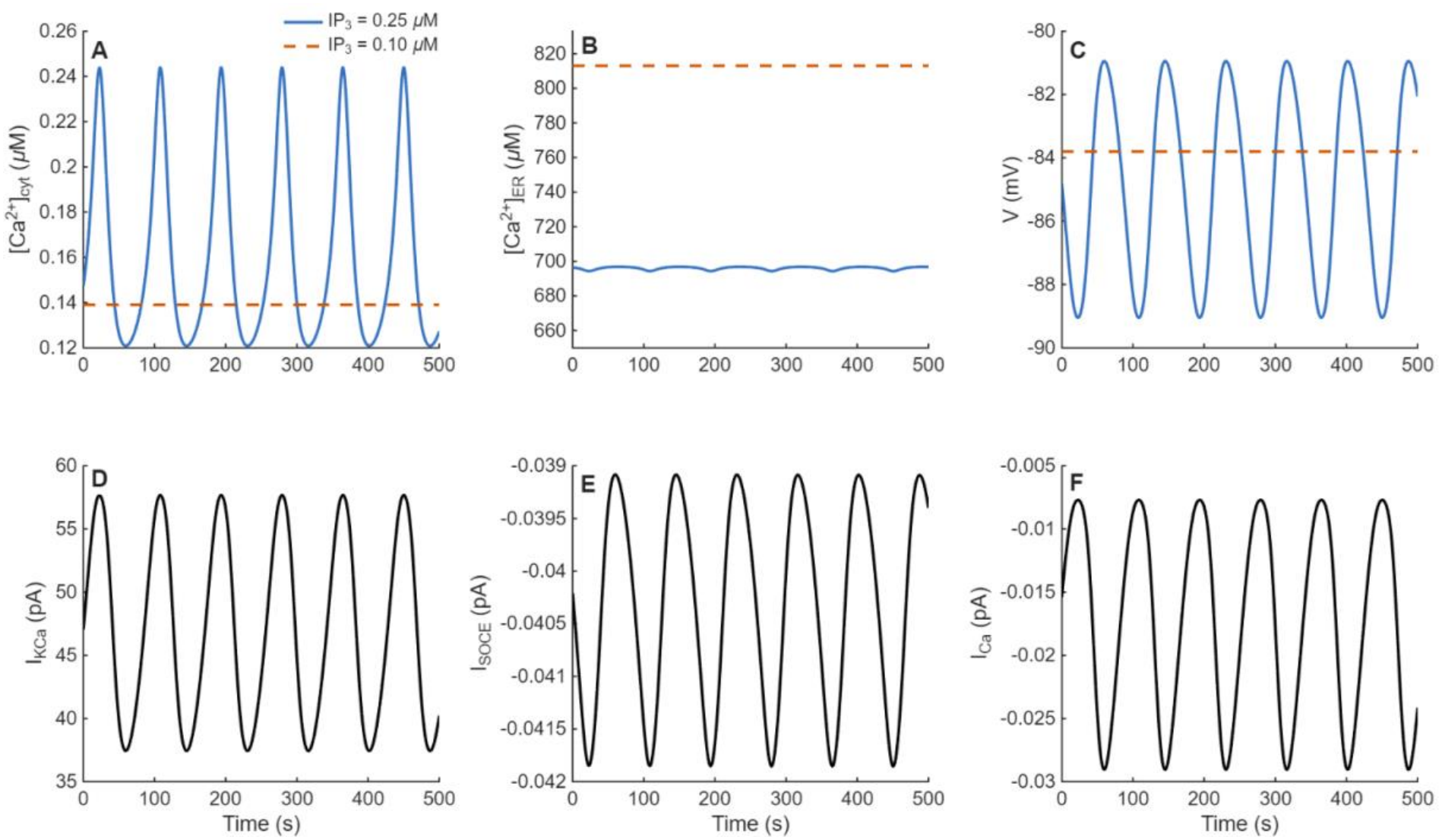
Typical behavior of the model of Ca^2+^ oscillations in glioblastoma cells schematized in Fig. 1B. The dashed red curves and the blue plain curves of panels A to C show the temporal evolutions of [Ca^2+^]_i_ (C_c_), [Ca^2+^]_ER_ (C_ER_) and membrane voltage (V) for an IP_3_ concentration equal to 0.1 μM and 0.25 μM, respectively. Each Ca^2+^ spike simulates the I_KCa_ current (panel D) that drives K^+^ influx and membrane hyperpolarization, as seen in panel C. Hyperpolarization increases the SOCE current by increasing the driving force for Ca^2+^ entry. For the I_Ca_ current, this effect is masked by its voltage dependence and the I_Ca_ current decreases with membrane hyperpolarization. Notice that a more negative current corresponds to a larger Ca^2+^ entry (see Equations (6) & (8)). Curves have been obtained by solving Equations (1)-(16) listed in the Methods section, with the values of parameters listed in Table 2, except for [IP_3_] = 0.25 μM and g_KCa_ = 500 nS. Initial conditions correspond to a point of the limit cycle.

**Table 1.** Changes in the number of pacemaker cells in glioblastoma cell populations (BG5 and S24) treated with the indicated inhibitors. Numbers indicate changes in the number of periodic cells with respect to control, identified in the cell populations as those presenting a standard deviation around their mean inter-spike interval < 15 s over a period of 30 min. Values are taken from Extended Data Fig. 2 of (Hausmann et al., 2023).

| **Target** | **Inhibitor** | **Change in periodic cells in BG5** | **Changes in periodic cells in S24** |
|---|---|---|---|
| PLC | U73122 | Complete loss | Complete loss |
| SERCA | Thapsigargin | 1.514 ± 0.641 | Complete loss |
| KCa3.1 | TRAM-34 | 0.362 ± 0.254 | 0.118 ± 0.081 |
| KCa3.1 | Senicapoc | 0.466 ± 0.375 | 0.142± 0.157 |
| SOCE | BTP2 | 1.494 ± 2.018 | 0.932 ± 1.125 |
| VGCC | Verapamil | 2.180 ± 0.444 | 2.121 ± 1.030 |
| VGCC | Mibefradil | 1.709 ± 0.840 | 2.451 ± 0.956 |

**Table 2.** Definitions and default values of the parameters.

| **Symbol** | **Description** | **Value** | **Units** |
|---|---|---|---|
| **b** | Rate constant of Ca<sup>2+</sup> leak from the ER | 0.001 | s<sup>-1</sup> |
| **C<sub>m</sub>** | Membrane capacitance | 0.00314 | nF |
| **f** | Calcium buffering capacity of the cytoplasm | 0.01 |  |
| **g<sub>Ca</sub>** | Conductance of voltage-gated Ca<sup>2+</sup> channels | 35 | nS |
| **g<sub>Ka</sub>** | Conductance of voltage-gated K<sup>+</sup> channels | 28 | nS |
| **g<sub>KCa</sub>** | Conductance of Ca<sup>2+</sup>-activated K<sup>+</sup> channels (KCa3.1) | 100 | nS |
| **g<sub>L</sub>** | Leak conductance | 2.5 | nS |
| **g<sub>Na</sub>** | Conductance of voltage-gated Na<sup>+</sup> channels | 172 | nS |
| **g<sub>NCX</sub>** | Conductance of Na<sup>+</sup>/Ca<sup>2+</sup> exchanger | 0.00015 | nS |
| **g<sub>so</sub>** | Conductance of SOCE channels | 0.04 | nS |
| **IP<sub>3</sub>** | IP<sub>3</sub> concentration | 0.5 | μM |
| **K** | IP<sub>3</sub> dissociation constant of IP<sub>3</sub>R | 1 | μM |
| **k<sub>-</sub>** | Kinetic constant of Ca<sup>2+</sup> unbinding from the inhibitory Ca<sup>2+</sup> binding site of the IP<sub>3</sub>R | 0.004 | s<sup>-1</sup> |
| **k<sub>+</sub>** | Kinetic constant of Ca<sup>2+</sup> binding to the inhibitory Ca<sup>2+</sup> binding site of the IP<sub>3</sub>R | 40 | s<sup>-1</sup>μM<sup>-4</sup> |
| **k<sub>1</sub>** | Rate constant of Ca<sup>2+</sup> flux through the IP<sub>3</sub>R | 0.2 | s<sup>-1</sup> |
| **K<sub>A</sub>** | Ca<sup>2+</sup> dissociation constant of the IP<sub>3</sub>R (activating site) | 0.4 | μM |
| **K<sub>DKCa</sub>** | Sensitivity of KCa channels to Ca<sup>2+</sup> | 0.4 (KCa3.1)<br>0.8 (KCa 2.3) | μM |
| **K<sub>e</sub>** | Ca<sup>2+</sup> dissociation constant of SERCA | 0.21 | μM |
| **K<sub>NCX</sub>** | Ca<sup>2+</sup> dissociation constant of NCX exchanger | 1 | μM |
| **K<sub>p</sub>** | Ca<sup>2+</sup> dissociation constant of PMCA | 1.5 | μM |
| **K<sub>s</sub>** | Ca<sup>2+</sup> dissociation constant of STIM | 200 | μM |
| **na** | Hill coefficient of Ca<sup>2+</sup> binding to the activating Ca<sup>2+</sup> binding site of the IP<sub>3</sub>R | 3 |  |
| **ni** | Hill coefficient of Ca<sup>2+</sup> binding to the inhibitory Ca<sup>2+</sup> binding site of the IP<sub>3</sub>R | 4 |  |
| **V<sub>Ca</sub>** | Equilibrium potential for Ca<sup>2+</sup> ions | 80 | mV |
| **V<sub>e</sub>** | SERCA maximum velocity | 0.048 | μM/s |
| **V<sub>K</sub>** | Equilibrium potential for K<sup>+</sup> | -90 | mV |
| **V<sub>L</sub>** | Equilibrium potential for leak current | -66 | mV |
| **V<sub>Na</sub>** | Equilibrium potential for Na<sup>+</sup> | 55 | mV |
| **V<sub>NCX</sub>** | Equilibrium potential for NCX exchanger | -20 | mV |
| **V<sub>p</sub>** | PMCA maximum velocity | 0.004 | μM/s |
| **V<sub>soce</sub>** | Equilibrium potential of SOCE Channel | 64 | mV |
| **α** | Ratio between the cytosol and ER volumes | 20 |  |

In Fig. 2, values of [IP₃] and of the KCa channel conductance were chosen to yield an oscillation period of 87 s, falling within the range of average interspike intervals measured in periodic cells (Hausmann et al., 2023). These oscillations are accompanied by periodic variations in [Ca²⁺]_ER_ and in plasma membrane voltage (Fig. 2B, 2C). Increases in cytosolic Ca²⁺ activate the I_KCa_ current (Fig. 2D), which hyperpolarizes the membrane. This hyperpolarization enhances the driving force for Ca²⁺ entry through I_SOCE_ (Equation 5).

Importantly, I_SOCE_-mediated Ca²⁺ influx, which is opposite to the current (Fig. 2E, Equation 6), is in phase with the Ca²⁺ oscillations, reaching its maximum at the peak of cytosolic Ca²⁺. Although SOCE activity is inversely related to ER Ca²⁺ content, the voltage effect dominates because [Ca²⁺]_ER_ is well above the STIM1 binding constant (K_S_ = 200 μM) and its oscillatory variations remain small. In contrast, Ca²⁺ entry through voltage-gated Ca²⁺ channels, which is favoured by depolarization, occurs out of phase with the cytosolic Ca²⁺ oscillations (Fig. 2F).

In summary, the model integrating the classical IP₃R/SERCA oscillator with voltage-dependent plasma-membrane mechanisms, including the Ca^2+^-activated K^+^ current, reproduces slow, small-amplitude Ca²⁺ oscillations accompanied by moderate voltage changes. In the next sections, we investigate how these membrane voltage in turn regulates the occurrence of Ca^2+^ oscillations.

### *In silico* pharmacological screening

The mechanism underlying Ca²⁺ oscillations in pacemaker glioblastoma cells was examined experimentally using selective pharmacological inhibitors. In this section, we compare the model predictions (Fig. 3A) with these experimental observations (Table 1). The comparison focuses exclusively on data obtained from pacemaker cells that are the intrinsic oscillators and transmit oscillatory activity to other cells connected through TMs.

**Figure 3.**
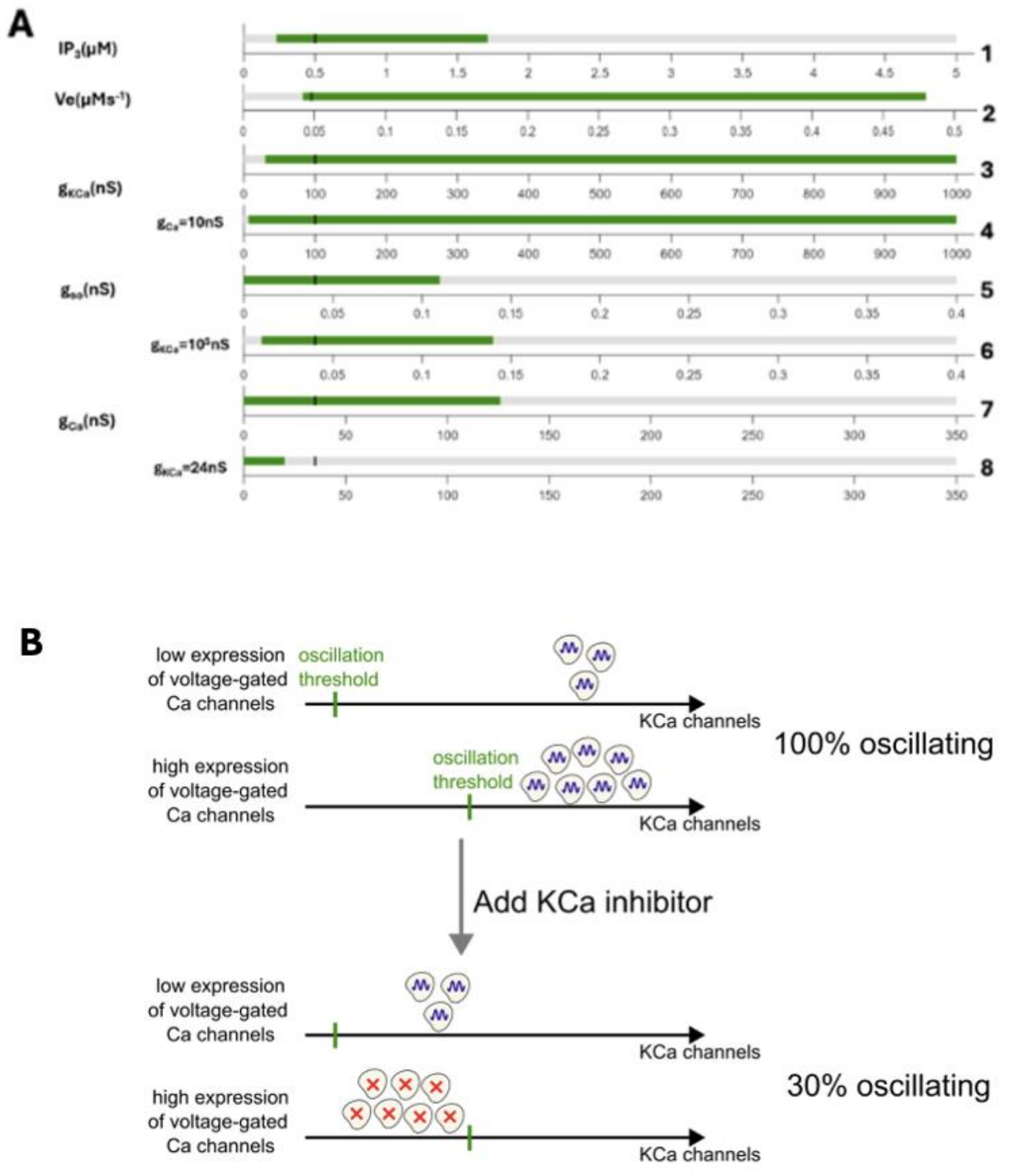
**A:** Dependence of the oscillatory activity on key parameters of the system. For each parameter, the green zones indicate the ranges of values where the steady state is unstable (where oscillations occur) and the gray zones the ranges of values where the steady state is stable. In each row, the default value of the parameter investigated is indicated as a bold dash in the line. The range of values considered starts at zero and ends at ten times the default value of the parameter under investigation. If another parameter than the one being explored is changed with respect to its default value, the value is indicated in the second column. **B**: Schematic representation of the experimental interpretation of the simulation results shown in panel A. The effect of a KCa inhibitor is to reduce gKCa. For the default value of the parameters, decreasing gKCa from its standard value 100 nS to 10 nS leads to the disappearance of the oscillations (third row of panel A). However, when the value of gCa (cell conductance of the VGCC) is lower than its default value (i.e. 10 nS instead of 35 nS), oscillations do not disappear when gKCa is set to zero (row 4 of panel A). Therefore, the addition of an inhibitor of the KCa channels only suppresses oscillations in cells having a relatively high level of expression of the VGCC. This leads to a mitigated effect of the KCa inhibitors on the fraction of periodic cells, as observed experimentally (see Table 1).

In Fig. 3A, model parameters were varied individually, and the ability of the system to oscillate was evaluated by numerically determining whether the steady state was stable or unstable. Each parameter’s default value is indicated by a vertical black bar, and the explored range extends from 0 to ten times this default value, while all other parameters were kept constant unless indicated. The first row illustrates that oscillations occur for [IP₃] values between 0.23 μM and 1.71 μM. Consistent with this prediction, Ca²⁺ oscillations were fully abolished in BG5 and S24 cell lines when IP₃ synthesis was inhibited using the PLC blocker U73122. Likewise, thapsigargin-inhibition of SERCA pumps, which transport Ca²⁺ from the cytosol into the ER, completely eliminated oscillatory activity in S24 glioblastoma cells. This is in line with simulations results showing the disappearance of oscillations when decreasing the maximal rate of the SERCA pumps, V_e_. Thus, both in the experiments and in the model, glioblastoma cells exhibit a strict dependence of their Ca²⁺ oscillations on ER–cytosol Ca²⁺ exchange, a feature shared with most other cell types (Berridge et al., 2003; Komin et al., 2015; Dupont et al., 2016).

We next analyzed the impact of modifying the total KCa conductance in the simulated cell. As shown in row 3 of Fig. 3A, for the default parameter set, oscillations occur only if g_KCa_ exceeds 29 nS, corresponding to approximately 970 KCa3.1 channels (see also Fig. 5B). However, when the number of voltage-gated Ca²⁺ channels (VGCC) is reduced (i.e., lower g_Ca_), oscillations can occur even in cells with very few KCa channels. This agrees with the experimental observation that neither Senicapoc nor TRAM-34 fully suppressed Ca²⁺ oscillations (Hausmann et al., 2023). Instead, these inhibitors decreased the proportion of pacemaker cells by ∼3-fold in average. As explained schematically in Fig. 3B, the model predicts that this partial effect reflects heterogeneity in VGCC expression: cells expressing relatively few VGCCs can oscillate even when KCa channels are inhibited.

The requirement for SOCE was examined experimentally using BTP2 (Table 1). The moderate reduction in oscillations induced by this ORAI1 inhibitor aligns with the simulation results shown in rows 5 and 6 of Fig. 3A. In the model, a decrease in SOCE indeed abolishes oscillations only in cells expressing KCa channels in large amount. In cells with lower KCa conductance —corresponding to the default parameter set—SOCE inhibition does not suppress oscillations. Notably, in these cells, KCa channels are, however, required for oscillations (see row 3 of Fig. 3A), indicating that their role is not mediated through SOCE.

The influence of VGCCs on the oscillatory regime is represented in the last two rows of Fig. 3A. For the default parameter values, oscillations are predicted to be insensitive to VGCC inhibition. However, in cells with low KCa expression that would otherwise fail to oscillate, the model suggests that Ca²⁺ oscillations can be induced by VGCC inhibitors. This prediction is consistent with the experimentally observed increase in the number of oscillatory cells upon treatment with verapamil, mibefradil (Table 1), ω-conotoxin or ω-agatoxin (Wang et al., 2026).

Additional potential regulatory targets were explored *in silico*. This exploration showed that, besides the effects shown in Fig. 3A, only a decrease in activity of the NCX exchanger could suppress oscillations. If g_NCX_ is lower than 40% of its default value, a stable concentration of Ca^2+^ is established in the model.

In conclusion, the experimental responses of glioblastoma cells to pharmacological perturbations are well reproduced by the model. The analysis additionally suggests that the diversity of Ca²⁺ signaling behaviors and drug sensitivities observed across glioblastoma cell populations arises from intrinsic heterogeneity in KCa channels and VGCC expression. Finally, NCX inhibition emerges as a novel potential therapeutic target for glioblastoma pacemaker inhibition.

### Involvement of Ca^2+^ sensitive K^+^ channels in the oscillatory mechanism

As discussed above, the number of periodic glioblastoma cells significantly decreases in the presence of an inhibitor of KCa3.1 channels (TRAM-34 or Senicapoc, see Table 1). The observed requirement for these K^+^ channels for the onset and maintenance of Ca^2+^ oscillations is a rather unique characteristic of Ca^2+^ oscillations in these cells. It thus constitutes a privileged therapeutic target to inhibit Ca^2+^ oscillations that promote the proliferation of tumor cells. In this section, we use the model to decipher the molecular mechanism by which these channels promote the oscillations.

Bifurcation diagrams shown in Fig. 4 show the steady state values of [Ca^2+^]_i_ (left), i.e. C_c_ in the model, and voltage (right) for increasing values of the total KCa conductance in the cell. This parameter, represented by g_KCa_ expressed in nS, corresponds to the total number of KCa3.1 channels in the PM multiplied by their single channel conductance, i.e. 0.03 nS. When the steady state is unstable –indicated by a dashed line–, the graphs also show the maximal and minimal values reached during oscillations with the green lines. At very low g_KCa_ (0.3 nS corresponding to 10 channels), the cell is in a resting state with [Ca^2+^]_i_ ≈ 0.4 μM and V ≈ -70 mV (Fig. 4A). The relatively high concentration of Ca^2+^ is due to Ca^2+^ release from the ER through the IP_3_R given that [IP_3_] = 0.5 μM, and to Ca^2+^ entry through VGCC. Indeed, if the total conductance of these channels is decreased (g_Ca_ = 10 instead of 35 nS), [Ca^2+^]_i_ is significantly lower (Fig. 4B). This flux disfavors Ca^2+^ oscillations as it is constant in time and masks the possible biphasic regulation of the IP_3_R allowing oscillations. Thus [Ca^2+^]_i_ is stable and not oscillatory. Because their K_D_ of Ca^2+^ binding equals 0.4 μM, KCa3.1 channels are already rather active under resting conditions and voltage thus decreases when gKCa increases. For the default values of the parameters (Fig. 4A), a bifurcation to an oscillatory regime occurs at g_KCa_ = 29 nS. The corresponding cytosolic Ca^2+^ concentration and voltage values at the bifurcation points are 0.21 μM and -77 mV, respectively. This low voltage prevents significant Ca^2+^ entry through VGCC, which favors oscillations. Accordingly, the bifurcation occurs at a smaller value of g_KCa_ (6.3 nS) if g_Ca_ = 10 nS instead of 35 nS (Fig. 4B).

**Figure 4.**
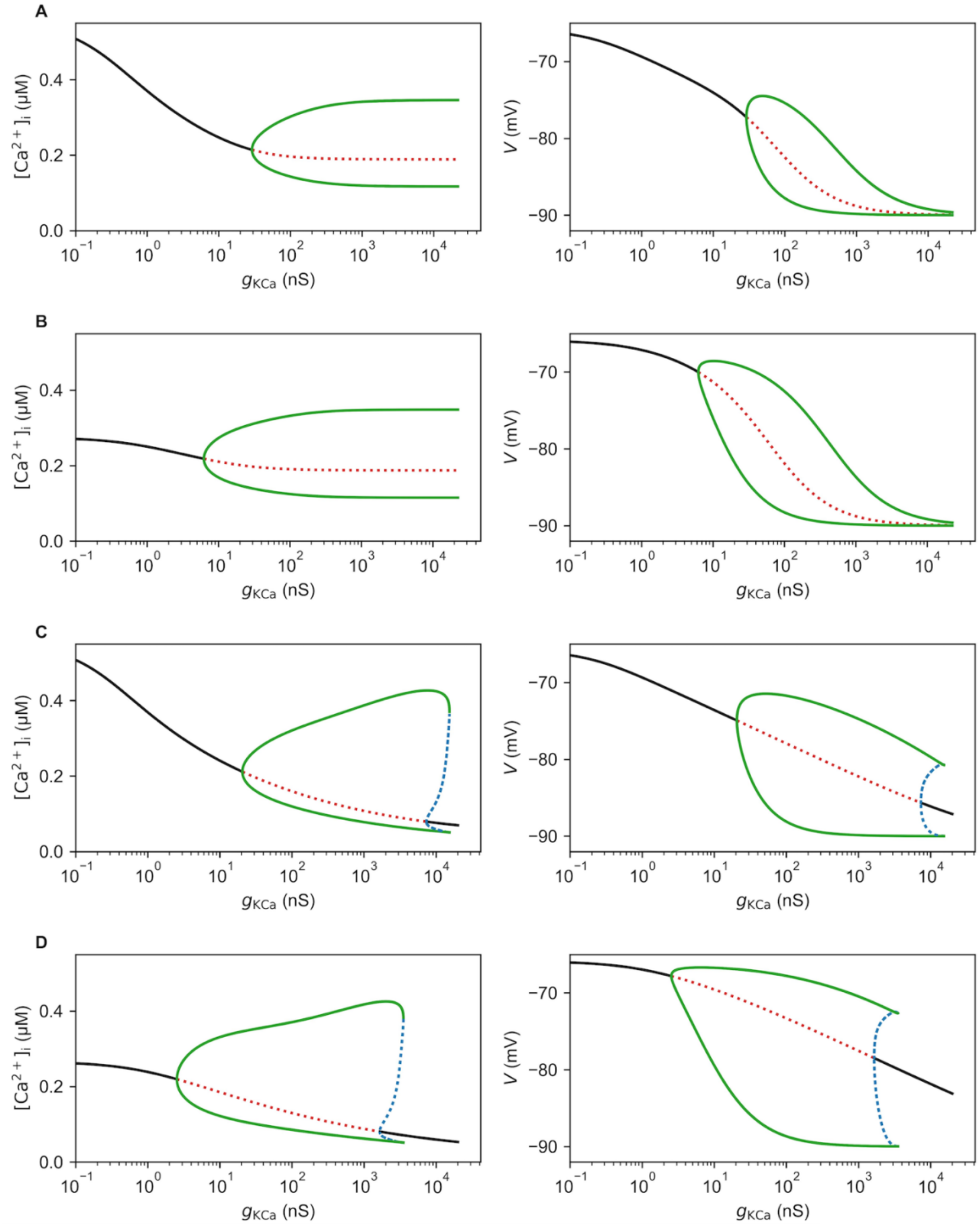
Bifurcation diagrams showing the steady states and oscillatory solutions of the model of Ca^2+^ oscillations in glioblastoma cells defined by Equations (1)-(16) using the default values of parameters listed in Table 2 except for g_Ca_ = 10 nS for panels B, g_so_ = 0 for panels C, and g_Ca_ = 10 nS and g_so_ = 0 for panel D. Panels on the left show [Ca^2+^]_i_ (C_c_)and panels on the right, membrane voltage (V). The stable and unstable steady states are shown with plain black and dotted red curves, respectively. Green curves indicate the maximum and minimum values reached during oscillations. Blue dashed lines show the maximum and minimum values of the unstable periodic orbits.

Upon further increase in g_KCa_, oscillations are maintained with increasing amplitudes. Membrane hyperpolarization indeed promotes Ca^2+^ entry through SOCE that is maximal at the peak of [Ca^2+^]_i_ and thus favors the oscillations. In the absence of SOCE, these oscillations disappear for large values of g_KCa_ and a low resting level of Ca^2+^ is established because cell Ca^2+^ loss via PMCA and NCX is not sufficiently compensated by Ca^2+^ entry. The impact of SOCE can be visualized by looking at the bifurcation diagrams computed at g_SO_=0 (Fig. 4C and Fig. 4D). In these cases, the oscillations disappear at high g_KCa_ and [Ca^2+^]_i_ decreases significantly.

The balance between KCa channels and VGCC that enables oscillatory Ca^2+^ activity is further illustrated in Fig. 5A: oscillations arise when the overall cell conductance of the KCa channels exceeds that of the VGCC, the limit of the oscillatory region corresponding roughly to a diagonal in the (g_KCa_, g_Ca_) plane. In contrast, KCa channels and IP_3_ are simultaneously required for oscillations (Fig. 5B).

**Figure 5.**
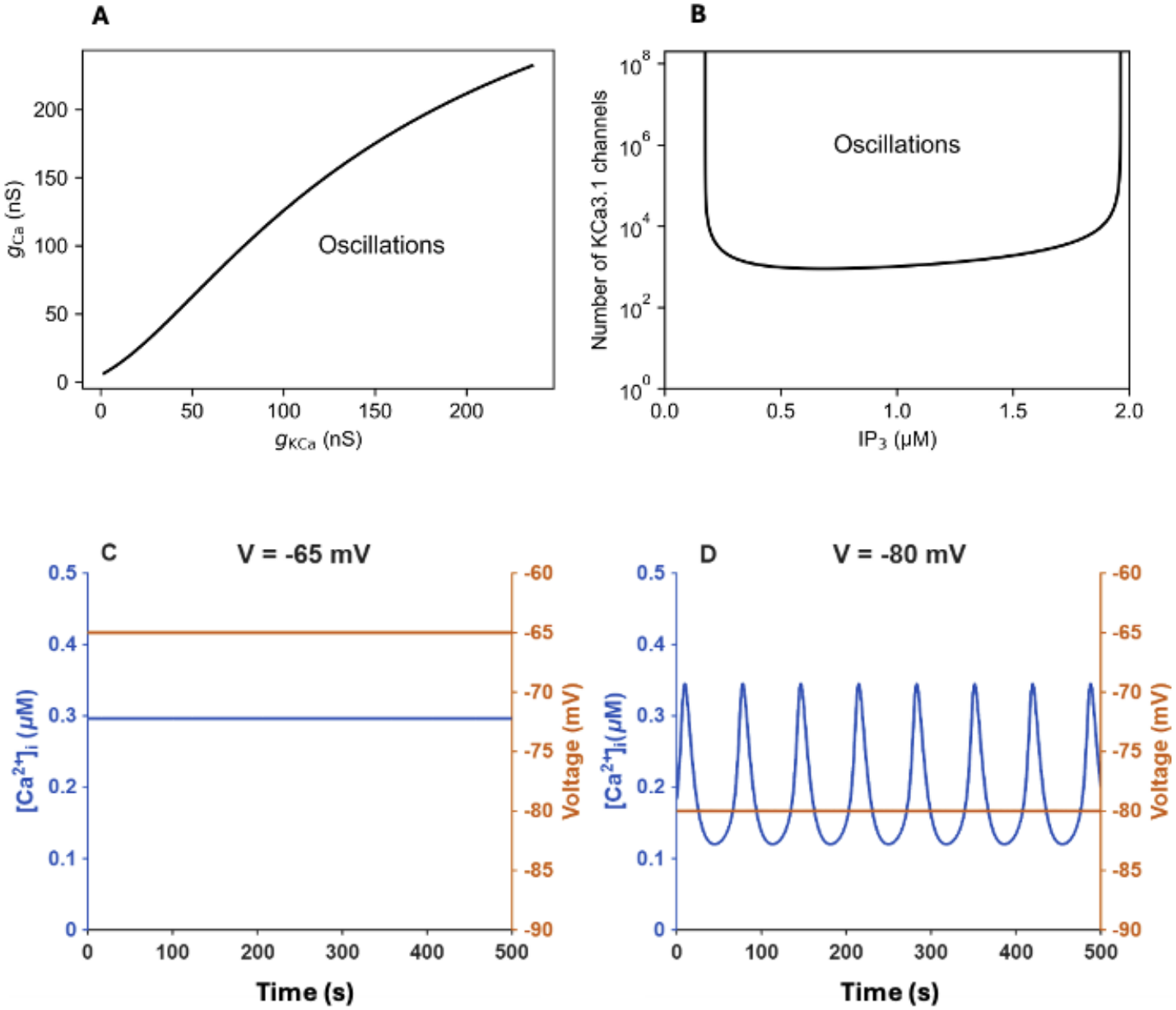
**A:** Two parameter bifurcation diagram showing the zone of oscillatory behavior in the (g_KCa_, g_Ca_) plane for the model of Ca^2+^ oscillations in glioblastoma cells defined by Equations (1)-(16) using the default values of parameters listed in Table 2. The larger the total cell conductance of VGCC, the larger the total cell conductance of KCa channels required to obtain oscillations. **B:** Two parameter bifurcation diagram showing the number of KCa3.1 channels and IP_3_ concentrations required to obtain oscillations. All other parameters are set to their default values. The single channel conductance of KCa3.1 channels is set to 30pS. **C & D:** Model behavior upon constant membrane voltage. Decreasing membrane voltage from -65 mV (panel C) to -80 mV (panel D) is sufficient to induce Ca^2+^ oscillations. Curves have been obtained by solving Equations (1)-(15) listed in the Methods section, with the indicated value of membrane voltage V and the values of parameters listed in Table 2, except for [IP_3_] = 0.5 μM and gCa = 10 nS. Initial conditions correspond to the steady-state (panel C) or to one point of the limit cycle (panel D).

While IP_3_ receptor activity is essential for the generation of oscillations, K_Ca_ channel activity can be replaced by another mechanism capable of maintaining the plasma membrane hyperpolarized. Consistent with this notion, when voltage is fixed in the model, Ca^2+^ concentration evolves from a stable to an oscillatory state when decreasing voltage from -65 mV to -80 mV (Fig. 5C and 5D). Such a scenario may reflect the behavior of a subset of glioblastoma cells connected through tumor microtubes, in which gap junction-mediated electrical coupling controls membrane voltage.

In conclusion, the model uncovers a double role played by the hyperpolarizing KCa current. On the one hand, these channels decrease Ca^2+^ entry via VGCC at low expression levels, and on the other hand they promote refilling of cell Ca^2+^ by increasing the driving force for Ca^2+^ entry via SOCE at higher expression levels. I_Ca_ and SOCE currents have contrasting effects because the latter is more active when the PM is most hyperpolarized, i.e. at the peak of a Ca^2+^ oscillation, and thus reinforces the oscillatory character, while the former favors Ca^2+^ entry at the minimum of the cytosolic Ca^2+^ fluctuation and favors a constant signal (Fig. 2).

### Impact of the specific type of KCa channels

KCa3.1 channels display a single channel conductance of 0.03 nS and a K_D_ for activation by Ca^2+^ equal to 0.4 μM. They are thus classified as high conductance, high sensitivity K^+^ channels. This type of KCa channels, first identified as key players for Ca^2+^ oscillations in glioblastoma, was considered in all the simulation results shown here above. Expression of other types of Ca^2+^-sensitive K^+^ channels in glioblastoma cells was recently uncovered (Ganser et al., 2023; Zhang et al., 2025; Hoffmann et al., in press). Their potency to support Ca^2+^ oscillations is shown in Fig. 6A, depending on the concentration of IP_3_ and the number of expressed channels. This number is equivalent to the total conductance divided by the single channel conductance. Because they have a smaller conductance (0.01 nS) and a reduced Ca^2+^ sensitivity (K_D_ = 0.8 μM), a larger number of KCa2.3 channels than of KCa3.1 is required to obtain oscillations (compare Fig. 5B and Fig. 6A). Thus, the model predicts that KCa3.1 are more prone to induce oscillations than KCa2.3 channels. In line with this prediction, quantification of KCNN3 (KCa2.3) and KCCN4 (KCa3.1) expression shows a larger expression of KCNN3 (KCa2.3), both in S24 and BG5 cells (Fig. 6B and 6C). This observation is valid among all fractions of cells classified according to their propensitiy of acting as a pacemaker cell, as determined by their integrated Ca^2+^ activity (Caprola, see Hoffmann et al., in press). However, in both cell lines, pharmacological inhibition of KCa2.3 by eldefosine or of KCa3.1 by senicapoc leads to similar reductions in the fraction of periodic cells (Fig. 6D and 6E). Thus, although less expressed, KCa3.1 channels contribute to the pacemaker activity to the same extent as KCa2.3, suggesting that they are more potent in inducing Ca^2+^ oscillations, as predicted by the model.

**Figure 6:**
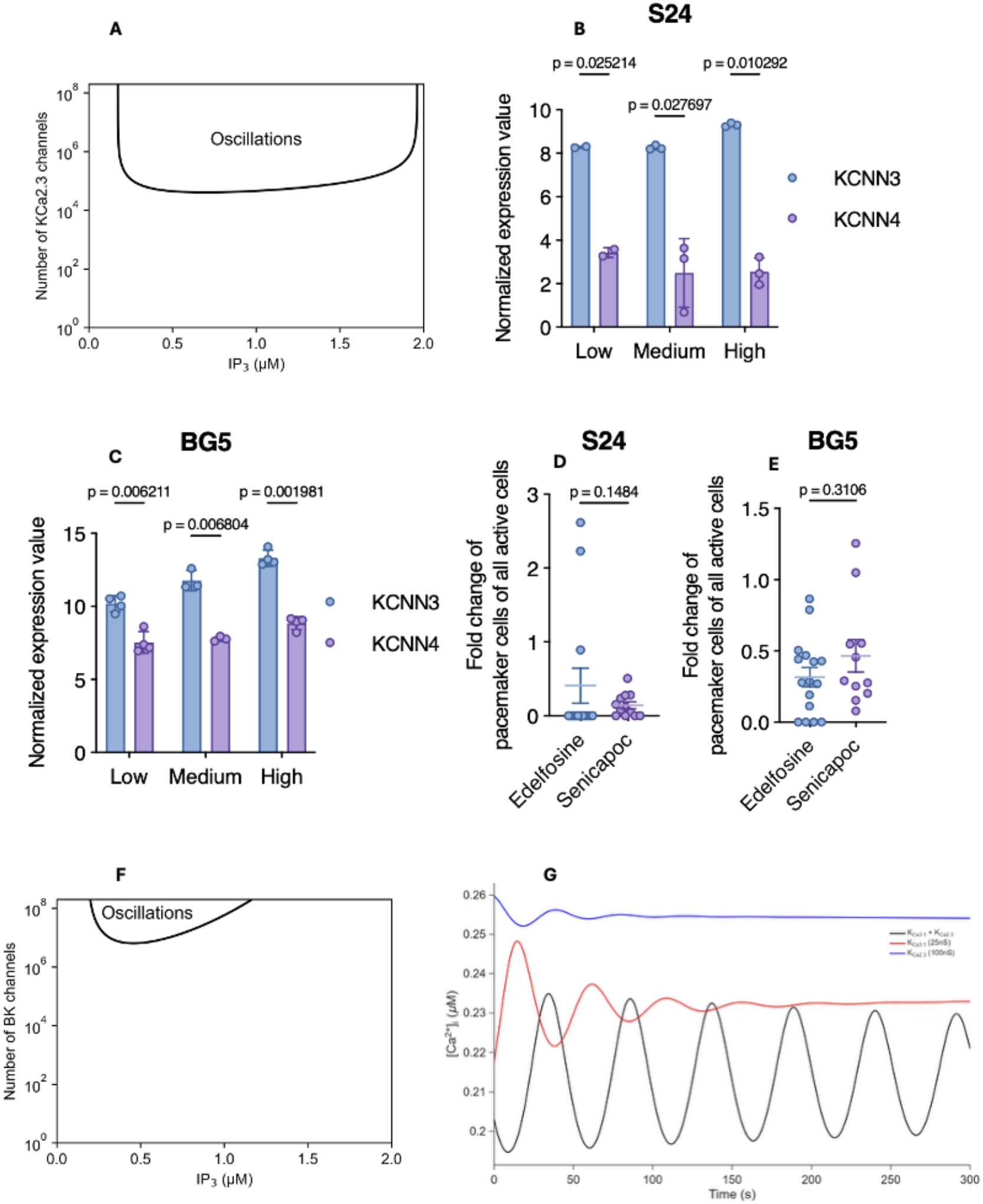
**A:** Two parameter bifurcation diagram showing the number of KCa2.3 channels and IP_3_ concentration required to get oscillations. All other parameters are set to their default values. The single channel conductance of KCa2.3 channels is set to 10pS and their K_D_ for Ca^2+^ binding to 0.8 μM. **B:** Mean *KCNN3* (KCa2.3) and *KCNN4* (KCa3.1) RNA expression in S24 glioblastoma cells stratified by Caprola groups, n = 3 replicates. **C:** Mean *KCNN3* and *KCNN4* RNA expression in BG5 glioblastoma cells stratified by Caprola groups, n = 3 replicates. See Hoffmann *et al*. (in press) for details. **D:** Fold change of fraction of periodic cells of all active cells upon treatment of S24 cells with edelfosine (KCa2.3 inhibitor; n=14) and with senicapoc (KCa3.1 inhibitor; n=12). **E:** Fold change of fraction of periodic cells of all active cells upon treatment of BG5 cells with edelfosine (KCa2.3 inhibitor; n=14) and with senicapoc (KCa3.1 inhibitor; n=12) **F:** Two parameter bifurcation diagram showing the number of BK channels and IP_3_ concentrations required to obtain oscillations. All other parameters are set to their default values. In contrast to KCa3.1 and KCa2.3 channels, BK channels are voltage sensitive and their Ca^2+^ sensitivity is very low, such that they can only activate when they are very close to VGCC. They are modelled according to Equations (11) & (12) provided in the Methods section, with the parameter values listed therein. **G**: Simulation of the possible synergistic effect of KCa3.1 and KCa2.3 channels. The blue and red lines show the evolution of [Ca^2+^]_i_ in cells expressing a small number of KCa3.1 (blue, g_KCa_ = 25 nS) or of KCa2.3 (red, g_KCa_ = 100 nS). These levels of expression are not sufficient to induce Ca^2+^ oscillations. When these channels are supposed to be co-expressed in the same cell, sustained Ca^2+^ oscillations occur (black curve). Curves have been obtained by solving Equations (1)-(16) listed in the Methods section, with the values of parameters listed in Table 2, except for [IP_3_] = 0.5 μM and the indicated values of g_KCa_’s. For each curve, initial conditions correspond to the steady-state at [IP_3_] = 0.1 μM.

BK channels have also been detected in glioblastoma cells (Maliszewska-Olejniczak et al., 2025). In contrast to KCa3.1 and KCa2.3, these channels are not only Ca^2+^, but also voltage sensitive. Their single channel conductance is large (0.2-0.3 nS), but Ca^2+^ sensitivity is so low that they do not open in response to changes in global cytosolic Ca^2+^ concentration. However, when BK channels are located very close to Ca^2+^-permeable channels, they are exposed to the high Ca^2+^ concentrations reached in Ca^2+^ microdomains, which are sufficient to activate BK channels reliably (Hou et al., 2016). As shown in Fig. 6G, simulations indicate that BK channels would in principle also be able to sustain Ca^2+^ oscillations in glioblastoma cells but only at very high expression levels that are probably not reached in these cells (Hoffmann et al., in press). Moreover, these simulation results are based on the assumption that all BK channels are in close apposition to VGCC, which is certainly an overestimation.

The possible effect of combining different types of KCa channels is illustrated in Fig. 6G. The red and blue lines show the stable steady states corresponding to g_KCa3.1_= 25nS and g_KCa2.3_ = 100 nS. These two values are too low to promote Ca^2+^ oscillations. However, when these two KCa activities are combined in the same cell, they lead to Ca^2+^ oscillations (black line). This suggests that low expression levels of the two channel types may theoretically combine to lead to an oscillatory behavior.

Thus, all three types of KCa channels detected in glioblastoma cells are theoretically able to promote Ca^2+^ oscillations in the simulated cell. However, the number of such channels required strongly depends on the KCa channel type, being lowest for KCa3.1 and highest for BK. Accordingly, only KCa3.1 and Kca2.3 are likely to be relevant drivers of Ca^2+^ oscillations in glioblastoma under biologically plausible conditions.

## Discussion

In this study, we developed an operational model of Ca²⁺ dynamics in glioblastoma cells that captures the key role of KCa channels in shaping the intrinsic oscillatory behavior of these cells. The model reproduces the activity of these “periodic cells” identified within the glioblastoma network—cells that function as pacemakers and propagate their Ca²⁺ signals to neighboring cells connected through tumor microtubes. Our results suggest that Ca²⁺ oscillations arise from a mechanism involving periodic Ca²⁺ exchanges between the cytosol and the endoplasmic reticulum (ER). Changes in intracellular Ca²⁺ concentration in turn modulate membrane potential through the activation of KCa channels, which induce K⁺ efflux and membrane hyperpolarization. This agrees with the observed hyperpolarization of glioblastoma cells stimulated with bradykinin or histamine that are two IP_3_-generating agonists (Reetz and Reiser, 1996; Fioretti et al., 2009). Hyperpolarization decreases the activity of VGCCs, which are voltage-dependent but not Ca²⁺-regulated, thereby reducing a steady Ca²⁺ influx that competes with IP₃R-mediated Ca²⁺ release. We hypothesize that, at low membrane potentials, this residual Ca²⁺ influx is carried by T-type Ca²⁺ channels (Latour et al., 2003). Moreover, KCa-induced hyperpolarization promotes Ca²⁺ entry through the store-operated Ca²⁺ entry (SOCE) pathway. This SOCE-driven influx oscillates in phase with IP₃R-mediated Ca²⁺ release and supports the replenishment of cellular Ca²⁺ stores, thus sustaining the oscillatory regime. The robustness of the model is confirmed by its ability to reproduce experimentally observed responses to a variety of pharmacological inhibitors when changing the corresponding parameter values.

Recent studies have identified purinergic P2RY1 receptors as key regulators of Ca^2+^ transients in glioblastoma cells (Wang et al., 2026). Both genetic knockdown of P2RY1 and its pharmacological inhibition with BPTU markedly reduce Ca^2+^ activity. As these G protein-coupled receptors stimulate IP_3_ production upon activation by extracellular ATP or ADP (Wypych and Baranska et al., 2020), these findings are consistent with the model prediction that Ca^2+^ activity emerges only when IP_3_ concentration exceeds a critical threshold (e.g., Fig. 5B). Together, the experimental observations and model results indicate that P2RY1 receptors play a central role in driving IP_3_-dependent signaling and, consequently, Ca^2+^ dynamics in glioblastoma cells.

Simulations allow exploration of different KCa channel subtypes and indicate that KCa3.1 channels are more effective than KCa2.3 channels in generating oscillatory activity. The model also predicts that reducing VGCC activity enhances Ca²⁺ dynamics in glioblastoma cells, consistent with the observation that pharmacological inhibition of VGCCs using verapamil, mibefradil (Hausmann et al., 2023), ω-conotoxin or ω-agatoxin (Wang et al., 2026) increases the proportion of periodically active cells. Notably, VGCCs are reported to be under-expressed in several cancers, including brain tumors (Phan et al., 2017). The model further suggests other ways of suppressing Ca^2+^ oscillations that have not yet been tested experimentally in glioblastoma cells. In the model, a decrease in the Na⁺/Ca²⁺ exchanger (NCX) activity suppresses Ca²⁺ oscillations. The involvement of NCX is supported by evidence showing that inhibition of the exchanger with bepridil induces a rise in intracellular Ca²⁺ and a suppression of cell growth in U87 glioblastoma cells (Hu et al., 2019). Finally, because IP_3_ concentration is a key parameter that dictates the oscillatory behavior, it also appears as a privileged possible target to modulate Ca^2+^ activity by acting on its metabolism for example, as reported for the uveal melanoma (Onken et al., 2025).

The present findings indicate that Ca²⁺ oscillations in glioblastoma cells depend on an unusual regulatory mechanism. Notably, KCa channels have not previously been implicated in generating Ca²⁺ oscillations in other cell types. Furthermore, although Ca²⁺ entry through SOCE is typically required to sustain oscillatory activity, its inhibition does generally not prevent the occurrence of damped Ca²⁺ oscillations. In contrast, our model does not predict damped oscillations when KCa channels are absent. In a related model describing membrane potential and Ca²⁺ dynamics in airway smooth muscle cells, KCa channels and VGCCs exert minimal influence on Ca²⁺ oscillations, consistent with experimental observations (Boie et al., 2016). The KCa-dependent mechanism explored here in glioblastoma cells nevertheless echoes findings in T cells, although, to our knowledge, this has not yet been the subject of computational modelling. A strong connection between KCa channel activity, membrane hyperpolarization, and Ca²⁺ oscillations has been demonstrated in intact human T lymphocytes (Verheugen and Vijverberg, 1995). Interestingly, T-type VGCCs are also expressed in T lymphocytes (Wang et al., 2016), which suggests that the requirement for KCa channels for oscillatory activity may also rely on its effect on VGCCs.

Glioblastoma progression is strongly influenced by the propagation of Ca²⁺ oscillations through the interconnected network of glioblastoma cells linked via TMs. Intercellular communication within this network is mediated by connexin-43 gap junctions, which provide both electrical and chemical coupling. From a modelling perspective, Ca²⁺ dynamics at the network level can be explored by considering ensembles of cells endowed with defined Ca²⁺ and electrical permeabilities (Catacuzzeno et al., 2012; Shyntar and Hillen, 2026). The present model could therefore serve to examine how the type and expression levels of KCa channels, as well as other cell characteristics, influence the pulsing characteristics of periodically active cells. Another crucial question concerns the impact of network architecture, which has been shown to exhibit small-world and scale-free properties (Hausmann et al., 2023). Adding further complexity, glioblastoma progression is also enhanced through direct synaptic interactions between neurons and tumor cells. Neuronal glutamate release activates AMPA receptors present predominantly on glioblastoma TMs, thereby facilitating the spread of Ca²⁺ waves throughout the network and promoting tumor growth with extrinsic stimuli (Osswald et al., 2015; Beichert et al., 2025). Large-scale simulations of the entire network could help link the properties of individual cells to global Ca²⁺ dynamics.

Taken together, these findings will establish a quantitative framework for understanding the origin of Ca^2+^ oscillations in glioblastoma cells and reveal how intracellular signaling, membrane electrical properties, and intercellular coupling interact to generate complex Ca^2+^ dynamics that drives glioblastoma progression. By linking molecular mechanisms to emergent cellular behaviors, these models may serve for the rational design of strategies aimed at disrupting tumor-supportive signaling networks and serve as predictive tools for anticipating the system-level consequences of pharmacological perturbations before experimental or clinical evaluation.

## Acknowledgments

We thank Roberto Ornelas-Guevara for his suggestions about the model and Nine Lefevre for her careful proofreading of the manuscript.

## METHODS

### Model description

The model developed to describe intracellular Ca²⁺ dynamics in glioblastoma cells is outlined schematically in Figure 1B. It is constructed by combining kinetic expressions for the fluxes that play a dominant role in shaping cytosolic Ca²⁺ changes (Dupont et al., 2016). A distinctive feature of this model, compared with most existing models of Ca²⁺ oscillations, is the inclusion of KCa channels, which have been shown to be uniquely essential for generating intracellular Ca²⁺ rhythmic activity in glioblastoma cells (Hausmann et al., 2023). Incorporating these channels necessitates accounting for plasma membrane (PM) voltage dynamics, which mediate the coupling between Ca²⁺ fluxes and KCa channel activity, as detailed below. In this section, we successively present the equations governing Ca²⁺ dynamics and membrane voltage.

### Ca^2+^ fluxes

The cell domain is separated into the cytoplasm and the endoplasmic reticulum (ER), in which the Ca^2+^ concentrations are denoted by *C_c_* and *C_ER_*, respectively. In most cell types, the main mechanism involved in the formation of Ca^2+^ oscillations lies in the regulation of Ca^2+^ release from the endoplasmic reticulum (ER) through the IP_3_ receptor (IP_3_R). IP_3_R opening is sequentially activated and inhibited in response to increases in *C_c_*. The Ca^2+^ flux through the IP_3_R is accordingly described by the following Equation (Dupont and Croisier, 2010):

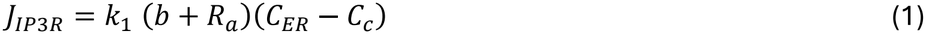

*R_a_*, the fraction of open IP_3_R, is given by

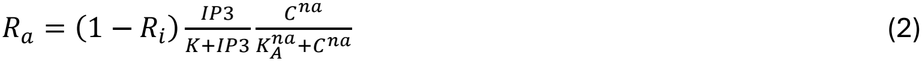

where *R_i_* represents the fraction of Ca^2+^-inhibited IP_3_R, which varies with time according to the evolution equation:

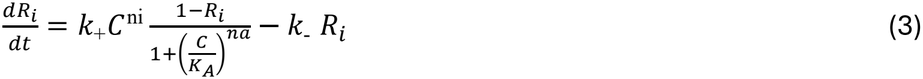

All parameters are defined in Table 2.

Besides Ca^2+^ release from the ER through the IP_3_R, store-operated Ca^2+^ entry (SOCE) is another process allowing an increase in cytosolic Ca^2+^ concentration. This mechanism relies on the interplay between the ER-resident protein STIM and PM-embedded ORAI1, in such a way that the flux is activated when the Ca^2+^ concentration in the ER (C_ER_) decreases. Following Croisier *et al*. (2013), the fraction of open SOCE channels is given by

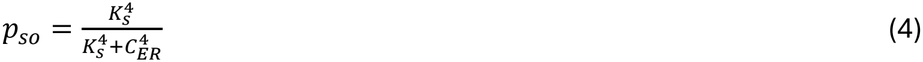

The associated Ca^2+^ current also depends on the difference between the membrane voltage and the SOCE reversal potential, such that

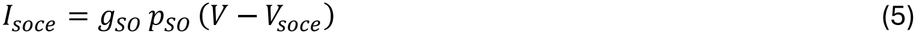

where *g_SO_* denotes the total conductance of all the ORAI1 channels in the cell. The corresponding Ca^2+^ flux is given by:

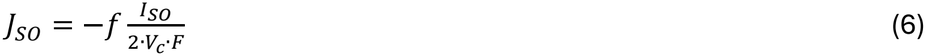

where *f* stands for the Ca^2+^ buffering capacity of the cytoplasm. *V_c_* is the volume of the cell and F the Faraday constant. The volume of a typical glial cell is equal to 5.2 10^-12^ L. Thus *J_SO_* = *I_SO_*⁄1.01, with the flux expressed in μMs^-1^ and the current in pA. The minus sign takes into account that Ca^2+^ entry corresponds to a negative current.

Ca^2+^ is cleared from the cytoplasm by two ATP-dependent Ca^2+^ pumps: SERCA, which returns Ca^2+^ into the ER, and PMCA that expels Ca^2+^ from the cell:

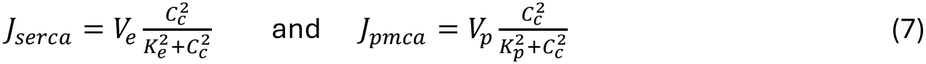

### Voltage-sensitive channels

Astrocytes, from which glioblastoma cells are mainly produced, express voltage-dependent ion channels at low densities (Schulte et al., 2022). The currents mediated by these channels contribute to maintaining ionic homeostasis and Ca^2+^ signaling, but not to action potential firing. The model considers the most prominent currents, i.e. voltage-gated Na^+^ (*I_Na_*), Ca^2+^ and K^+^ currents (*I_Ca_, I_K_*), as well as a leak current (*I_L_*). Only one type of each current is included for simplicity. These currents, depending only on membrane voltage, are described using the Hodgkin-Huxley formalism, with equations solved at steady state since currents evolve much faster than Ca^2+^ dynamics. These equations can be found in Prista von Bonhorst et al. (2022) or in the codes available as described below. The Ca^2+^ influx originating from the Ca^2+^ current is given by

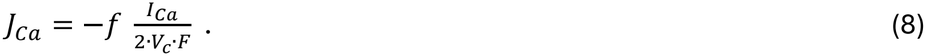

In addition to the SERCA and PMCA (Equations 7), the electrogenic Na^+^/Ca^2+^ exchanger also removes Ca^2+^ from the cytoplasm. The corresponding current and outward Ca^2+^ flux are given by:

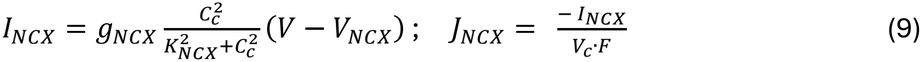

Importantly, glioblastoma cells express an anomalously large amount of Ca^2+^-sensitive K^+^ channels. KCa3.1 (KCNN4) and KCa2.3 (KCNN3) are not voltage-gated, but highly sensitive to Ca^2+^ concentration, i.e. have a low constant of Ca2+ binding. The corresponding K^+^ current is thus given by:

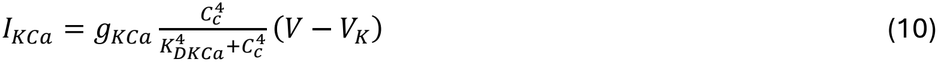

In the results shown in Fig. 6F, BK channels were simulated. These K^+^ channels are Ca^2+^ and voltage sensitive. They do not open at Ca^2+^ levels normally reached in the cytoplasm because their K_D_ for Ca^2+^ binding is high, in the range of a few μM. Considering that they sometimes co-localize with VGCC, they can become active upon opening of these channels that create Ca^2+^ microdomains, i.e. short-living regions of high Ca^2+^ concentrations spatially restricted around the mouth of the Ca^2+^ channel. Following Tsaneva-Atanosova et al. (2007), the Ca^2+^ sensitivity of the BK channels is introduced in the equations via a Ca^2+^-dependent shift of their voltage dependence. Moreover, because the Ca^2+^ concentration inside the microdomain surrounding the VGCC is not described in the model, its value is taken as proportional to the current through the VGCC. Thus,

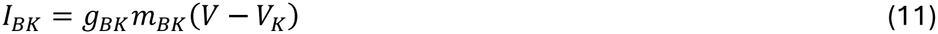

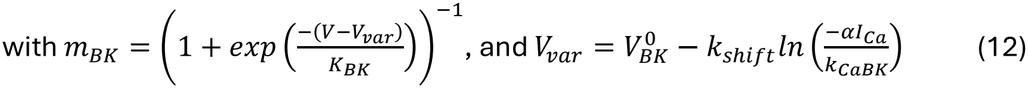

For the bifurcation diagram shown in Fig. 6F, *K_BK_* = 5 mV, *V_BK_*^0^ = -20 mV, *k_s_*_ℎ*ift*_ = 25 mV, *α* = 10 μM pA^-1^, *k_CaBK_* = 1 μM and *g_BK_* is taken as bifurcation parameter.

### Evolution equations

Combining the fluxes and currents defined in the above sections, the system is defined by four ordinary differential equations describing the evolution of the cytosolic Ca^2+^ concentration (C_c_), the fraction of inhibited IP_3_R (R_i_), the ER Ca^2+^ concentration (C_ER_) and membrane voltage (V).

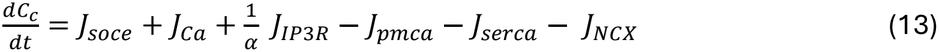

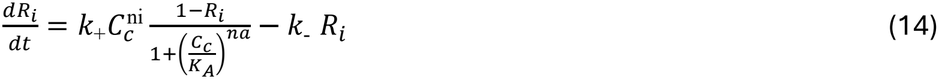

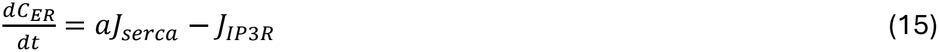

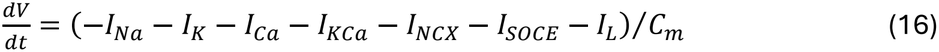

### Numerical methods

Equations were solved in Matlab, using the ode23s function. Bifurcation analyses were performed using the XPPAUT software (Free Software Foundation, Inc., Cambridge, MA, USA, http://www.math.pitt.edu/~bard/xpp/xpp.html). Codes can be found at https://github.com/genedupont/glioblastoma.

